# Functional Identification and Characterization of the Nuclear Localization Signal in RBBP5

**DOI:** 10.64898/2026.11.30.770364

**Authors:** Linchao Li, Siyi Ding, Xiaoye Yang, Xinran Li, Siyu Jin, Junjie Li, Xiaowei Tie, Luoxue Hua, Zifan Zhuang, Jiaang Chen, Tao Guo, Miao He, Kezhen Wang

**Author notes:** Corresponding authors at: Tao Guo,; Miao He,; Kezhen Wang,.

## Abstract

Retinoblastoma-Binding Protein 5 (RBBP5) functions as a transcription factor and serves as a core scaffolding subunit in several key histone-modifying complexes. In this study, we demonstrate that RBBP5 is a nuclear-localized protein that interacts with importin α, and that its nuclear import is mediated by the importin α/β1 pathway. We further identify its nuclear localization signal (NLS), which is responsible for directing the protein to the nucleus. Ablation of the NLS or mutation of K449/K450 within this motif sequesters RBBP5 in the cytoplasm and abolishes expression of its downstream targets, including ATAD5, CENPE, and CDC27. Fusing the NLS to either GFP or the NLS-deletion mutant of RBBP5 is sufficient to direct nuclear localization of both proteins. These findings lay a foundation for further investigation into the function of RBBP5 and also provide a basis for identifying the NLSs of other proteins.

## Introduction

The precise spatiotemporal regulation of gene expression is fundamental to cellular identity, development, and homeostasis. This regulation is orchestrated within the nucleus, a compartmentalized organelle whose boundary is defined by the nuclear envelope. Many proteins shuttle back and forth between the cytoplasm and the nucleus. Low-molecular-weight proteins frequently diffuse into the nucleus passively, whereas proteins larger than 60 kDa rely primarily on specific structural motifs instead of molecular weight for nuclear import [1–3]. The selective import of large proteins into the nucleus is mediated by nuclear pore complexes, and depends on specific amino acid sequences known as nuclear localization signals (NLSs). These signals are recognized by members of the Karyopherin (Kap)-β family, importin-α, exportins, and biportins—nuclear transport receptors that ferry cargoes into the nucleoplasm [4, 5]. Therefore, the identification and characterization of NLSs within nuclear proteins are crucial for understanding the mechanisms governing their function.

The canonical NLS function relies on positively charged clusters enriched in lysine and arginine. These clusters engage importin α via electrostatic attraction and hydrogen bonding, facilitating the assembly of the importin α/β complex and driving nuclear import [6]. Substituting key lysine or arginine residues with neutral alanine, the acetylation-mimicking glutamine, or negatively charged glutamic acid neutralizes or reverses the local positive charge, disrupts hydrogen bonding, and alters surface electrostatics [7]. Such mutations significantly impair or abolish NLS-importin α binding, thereby compromising or completely blocking protein nuclear localization.

RBBP5 (Retinoblastoma-Binding Protein 5) is evolutionarily conserved from yeast to humans [8], loss of whose function results in reduced brain size [9]. RBBP5 is described as a transcription factor that serves as a core scaffolding subunit for several critical histone-modifying complexes. Most notably, it is a vital component of the mixed-lineage leukemia (MLL) family/SET1 histone H3 lysine 4 (H3K4) methyltransferase complexes, which catalyze H3K4me3, a chromatin mark associated with active transcription [9]. Through its direct interaction with multiple complex members, including WDR5, ASH2L, and the catalytic SET domain proteins, RBBP5 is indispensable for the structural integrity and methyltransferase activity of these complexes [10–12]. Consequently, RBBP5 plays a non-redundant role in embryonic development, stem cell pluripotency, and hematopoiesis, and its dysregulation is implicated in various cancers [13, 14].

Despite its well-established nuclear localization and central role in chromatin-templated processes, the molecular determinants that target RBBP5 to the nucleus have remained less explored. While RBBP5 is known to co-localize and co-purify with other nuclear proteins, its intrinsic nuclear import mechanism has not been systematically delineated. Notably, transcription factors often typically contain four functional domains: a DNA-binding domain (DBD), a transcriptional regulatory domain (which includes activation or repression regions), oligomerization sites, and a NLS [15]. Furthermore, preliminary sequence analyses of RBBP5 have also suggested the presence of potential basic amino acid clusters that resemble classical monopartite or bipartite NLS motifs. However, these putative signals require rigorous experimental validation.

In the classical import pathway, importin α (KPNA) binds the NLS of a cargo protein in the cytoplasm and interacts with importin β1 (KPNB1), forming a trimeric complex that translocates through the nuclear pore [4, 16]. NLSs are generally classified into two major types: monopartite (MP) and bipartite signals, both of which are recognized by the importin α/β1 heterodimer [17, 18]. A monopartite NLS comprises a single cluster of 4-8 basic amino acids, typically containing four or more positively charged residues, specifically arginine (R) or lysine (K). In contrast, a bipartite NLS is characterized by two clusters of 2-3 positively charged amino acids separated by a 9-12 amino acid linker that includes several proline (P) residues. The consensus sequence can be represented as R/K(X)_10-12_KRXK [19, 20]. Importin-α uses two conserved pockets (major and minor) on its ARM-repeat groove to recognize monopartite, bipartite, and atypical cNLSs: monopartite cNLSs mainly bind the major site, atypical cNLSs bind the minor site, and bipartite cNLSs bridge both sites. This study aims to definitively identify and characterize the NLSs within human RBBP5. We employ a combination of bioinformatic prediction, live-cell imaging of GFP-tagged RBBP5 truncation and site-directed mutants, and quantitative nuclear import assays. Our findings identify a classical bipartite NLS within the central region of RBBP5 that is both necessary and sufficient for its robust nuclear import. Furthermore, we demonstrate that this NLS is functionally recognized by a nuclear transport receptor or receptor complex. Elucidating the nuclear targeting mechanism of RBBP5 not only fills a fundamental gap in our understanding of its cellular biology but also provides insights into the assembly of the H3K4 methyltransferase machinery within its proper nuclear compartment. This knowledge may inform future strategies aimed at modulating the activity of these complexes in disease contexts.

## Materials and methods

### Cell Culture

HEK293T and HeLa cells were maintained in DMEM supplemented with 10% FBS, 100 U/mL penicillin, and 100 μg/mL streptomycin. Cells were cultured at 37°C in a humidified 5% CO_2_ incubator.

### Plasmids and Reagents

The RBBP5-GFP construct was generated by PCR amplification of the RBBP5 coding sequence, followed by cloning into the peGFP-N1 vector. The RBBP5-GFP NLS deletion plasmid was constructed via PCR and ligation. Site-directed mutagenesis was performed using PrimeSTAR Max DNA Polymerase (Takara), with wild-type plasmids as templates. All constructs were verified by Sanger sequencing to ensure sequence fidelity. shRNAs constructs were generated by cloning target sequences into the pGreenPuro™ shRNA Cloning and Expression Lentivector (System Biosciences). Recombinant constructs were confirmed by DNA sequencing, and validated plasmids were prepared for downstream knockdown assays. The relative primer sequences used are provided in **Supplementary Table S1**.

### Fluorescence microscopy and Fn/c quantification

Fluorescence images were acquired using an epifluorescence microscope equipped with a 20×/0.75 NA objective lens. The image size was set to 1024 × 1024 pixels. Exposure time, excitation light intensity and gain were kept identical across all experimental groups to avoid acquisition bias. Nuclei were labeled with DAPI and imaged simultaneously with the target protein fluorescence channel.

Fn/c (nuclear-to-cytoplasmic fluorescence ratio) was quantified using ImageJ (NIH). The nuclear region of interest (ROI) was defined based on the DAPI signal. The cytoplasmic ROI was drawn within the same cell, excluding the nuclear area, cell periphery and noisy regions. Background fluorescence (Bg) intensity was measured from cell-free blank areas. Background-subtracted mean nuclear fluorescence: Fn = Fn (raw) - Bg; Background-subtracted mean cytoplasmic fluorescence: Fc = Fc (raw) − Bg; The Fn/c ratio was calculated as Fn/c = Fn/Fc [21, 22]. For each group, no less than 50 intact cells without abnormal protein aggregation were randomly selected for quantification. Fn/c values obtained by epifluorescence are semi-quantitative; out-of-focus light may compress nuclear/cytoplasmic contrast. Conclusions in this study rely on concordant nuclear-cytoplasmic fractionation WB rather than Fn/c magnitude alone.

### Co-immunoprecipitation (Co-IP) assays

HeLa cells were co-transfected with RBBP5-GFP and individual KPNA1-Myc–KPNA7-Myc plasmids. Cells were then lysed in Cell Lysis Buffer containing protease inhibitors for 10 min at 4°C. Protein A/G Magnetic beads (Bimake, HY-K0202) were washed twice with ice-cold PBS, and anti-Myc antibody (Proteintech, 16286-1-AP) was added for 12 h at 4°C with rotation. A total of 500 μg of protein was incubated with the magnetic beads–antibody complexes for 12 h at 4°C with rotation. The immunocomplexes were washed three times and resuspended in sample buffer containing 1% SDS at 100°C for 10 min, followed by western blotting. Antibodies used for immunoprecipitation, immunoblot analysis, and immunofluorescence included mouse mAb to GFP (Proteintech, 66002-1-Ig), rabbit mAb to Myc, and HRP-conjugated secondary antibodies to mouse (Sangon Biotech, D110087) or rabbit (Sangon Biotech, D110058).

### Quantitative Real-time RT-PCR (qRT-PCR) Analysis

Total RNA was extracted using Meszol Reagent (MesGen Biotechnology) according to the manufacturer’s protocol. 1 μg of total RNA was reverse transcribed using the EasyScript One-Step gDNA Removal and cDNA Synthesis SuperMix (TransGen Biotech, AE311-02). Real-time PCR was performed using SYBR Green (MesGen Biotechnology) on a StepOne Plus real-time PCR system (Applied Bioscience). GAPDH was used as the endogenous reference gene for both mouse and human samples. Relative gene expression was calculated using the 2^-ΔΔCt^ method. Details of all primers used are provided in **Supplementary Table S1**.

### Nuclear and cytoplasmic fractionation and insoluble component extraction

Nuclear and cytoplasmic fractions were separated using a nuclear-cytoplasmic protein preparation kit (Applygen Technologies, P1200) according to the manufacturer’s protocol. Cells were washed twice with cold PBS, and CEB-A was added to the cell culture dish. The cell suspension was collected into prechilled tubes, vortexed for 30 s, and kept on ice for 15 min (with vortexing for 15 s every 5 min). CEB-B was then added, the mixture was vortexed for 10 s, and incubated on ice for 1 min. After centrifugation at 12,000 × *g* for 5 min at 4°C, the supernatant (cytoplasmic fraction) was collected. The pellet was resuspended in CEB-A and CEB-B, vortexed for 10 s, incubated on ice for 1 min, and centrifuged at 1000 × *g* for 5 min at 4°C; this step was repeated once. After discarding the supernatant, NEB was added to the pellet, vortexed for 15 s, and incubated on ice for 30 min (with vortexing for 15 s every 10 min). Following centrifugation at 12,000 × *g* for 5 min at 4°C, the supernatant (nuclear fraction) was collected.

For the insoluble components, the pellet was resuspended in RIPA buffer (20 mM Tris-HCl, 150 mM NaCl, 1 mM EDTA, and 1% NP-40) with 10% SDS, vortexed for 30 s, incubated at 37°C with shaking (200 rpm) for 30 min, and then sonicated for 5 s. The supernatant (insoluble fraction) was analyzed by Western blot alongside the cytoplasmic and nuclear fractions.

### Immunoblot Analysis

Cells were lysed in Cell Lysis Buffer for Western/IP (Beyotime, P0013) containing protease and phosphatase inhibitors for 10 minutes at 4°C. Lysates were clarified by centrifugation at 12,000 × *g* for 15 minutes at 4°C. Protein concentrations were determined using a BCA Protein Assay Kit (Pierce). Proteins were subsequently separated by SDS-PAGE and transferred to PVDF membranes (Millipore) for immunoblot analysis using specific primary antibodies and HRP-conjugated secondary antibodies to mouse or rabbit. Detection was performed using chemiluminescence. Antibodies used for immunoblot analysis included rabbit polyclonal antibody to GFP (Proteintech, 50430-2-AP), rabbit polyclonal antibody to Laminin beta 1 (Proteintech, 23498-1-AP), rabbit polyclonal antibody to GAPDH (Proteintech, 10494-1-AP), ASH2L rabbit mAb (Zenbio, R23537), WDR5 rabbit mAb (Zenbio, R26104), Tri-Methyl-Histone H3-lys4 recombinant monoclonal antibody: H3K4me3 (Proteintech, 94908-3-RR), Histone H3 (genuinbiotech, 62053), HRP-conjugated secondary antibodies to mouse (Sangon Biotech, D110087) or rabbit (Sangon Biotech, D110058).

### Pharmacological inhibition of importin α/β1

Cells were incubated with BIMAX2 (importin α inhibitor; MedChemExpress, HY-P10600A) at a final concentration of 20 mM for 24 h, with double-distilled water used as the solvent for stock preparation. Importazole (importin β1 inhibitor; AmBeed, A528010) was applied at 20 mM for 24 h, and its stock solution was dissolved in DMSO. An equivalent volume of vehicle solvent was added to the corresponding control groups to exclude solvent interference.

## Results

### The nuclear import of RBBP5 depends on importin α and importin β1

Importin α and importin β1 are the principal proteins of the classical nuclear import pathway, facilitating the transport of proteins containing NLS from the cytoplasm to the nucleus. However, eukaryotic cells employ a diverse array of nuclear import proteins, many of which can independently execute the nuclear import process without dependence on importin α. To determine whether RBBP5 relies on the transport mediated by importin α and importin β1, we utilized BIMAX2 and Importazole to inhibit the nuclear import process associated with importin α/β1. The results showed that RBBP5 is predominantly localized in the nucleus, and that both BIMAX2 and Importazole shifted its localization to the cytoplasm (**Figure 1A-C**), and their application also affected the expression of ATAD5, CENPE and CDC27 (**Figure 1D**). The localization and transcriptional activity of endogenous RBBP5 can also be affected by BIMAX2 and Importazole (**Figure 1E,F**). Furthermore, we confirmed the interaction between RBBP5 and each importin α paralog (KPNA1-7) through interaction assays (**Figure 1G**). Thus, RBBP5 depends on the transport of multiple importin α paralogs, along with importin β1, from the cytoplasm to the nucleus.

**Figure 1.**
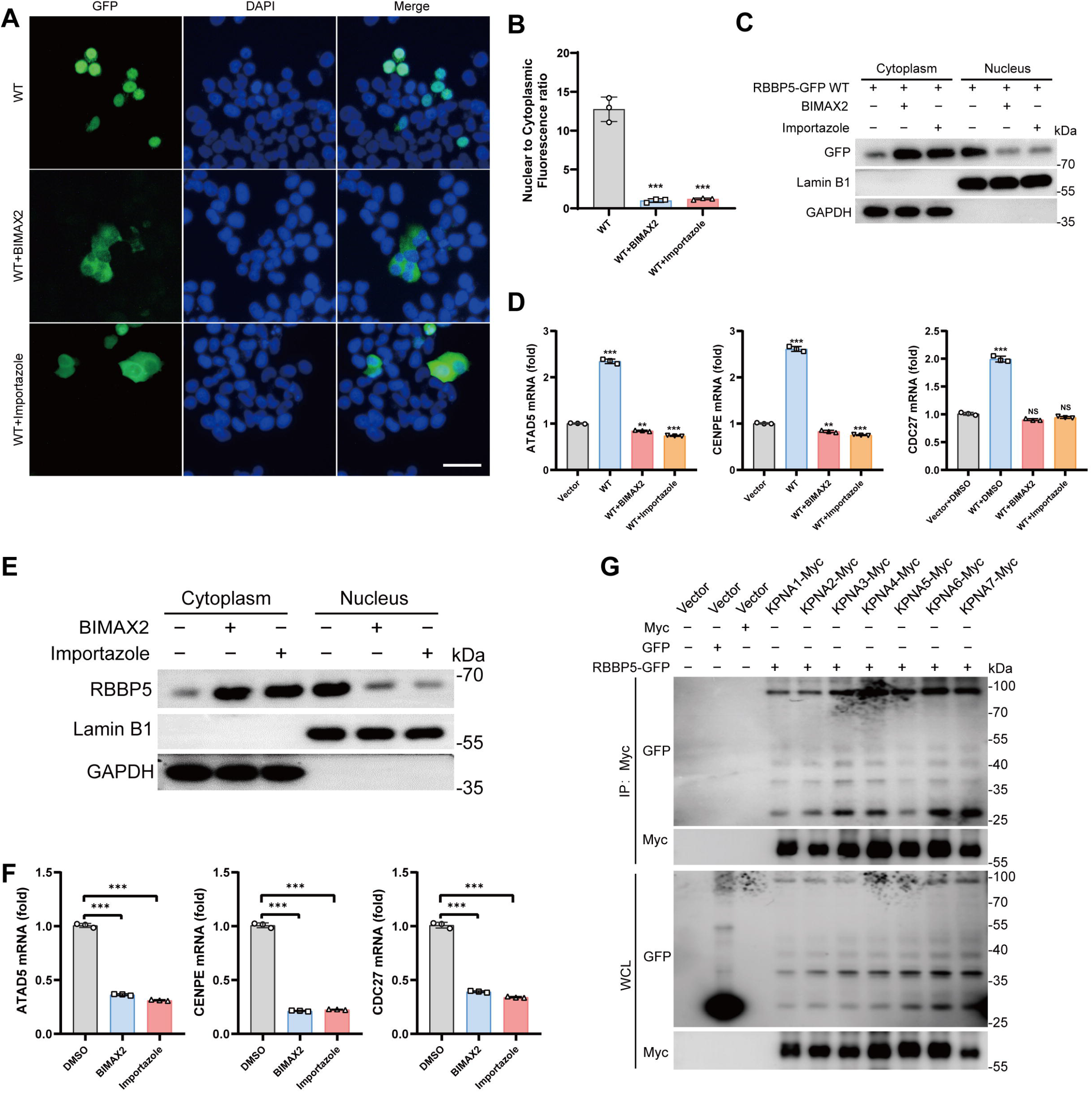
The nuclear entry process of RBBP5 depends on importin α and importin β1. (**A**) Subcellular localization of RBBP5 in HeLa cells transfected with RBBP5-GFP WT, under untreated, BIMAX2-treated and Importazole-treated conditions, as detected by fluorescence microscopy. Scale bar: 50 μm. (**B**) The nuclear to cytoplasmic fluorescence ratio in panel A. (**C**) WB analysis of RBBP5 distribution following nuclear cytoplasmic fractionation and extraction of insoluble material in cells transfected with RBBP5-GFP WT, under untreated, BIMAX2-treated and Importazole-treated conditions. Lamin B1 was used as the nuclear marker and GAPDH as the cytoplasmic marker. (**D**) qRT-PCR measurement of target gene expression in cells transfected with RBBP5-GFP WT, under untreated, BIMAX2-treated and Importazole-treated conditions. (**E**) WB analysis of endogenous RBBP5 distribution following nuclear cytoplasmic fractionation and extraction of insoluble material in cells treated by BIMAX2 or Importazole. (**F**) qRT-PCR measurement of target gene expression in cells treated by BIMAX2 or Importazole. (**G**) WB analysis of the interaction between RBBP5 and various KPNAs. Data represent mean ± SEM of 3 independent experiments. Significance by Student’s t-test: *P < 0.05, **P < 0.01, ***P < 0.001; NS, not significant.

### NLS of RBBP5 is identified and crucial for its transcriptional activity

To further identify the function of RBBP5 in transcriptional regulation, we firstly used the NLS prediction tool (https://nucpred.bioinfo.se/cgi-bin/single.cgi) to identify potential NLSs in human RBBP5 [23]. NUCDISC (https://www.genscript.com/psort.html) was also used to identify canonical monopartite (pat4/pat7) and bipartite cNLS motifs and output the NLS score [24]. The analysis predicted two putative NLSs: one spanning amino acids 436–453 (NLS1: KKRQSSADGSQPPKKKPK) and another spanning amino acids 475–506 (NLS2: GDGKSKKKQAGRPKGSKGKEKDSPFKPKLYKG) (**Supplementary Figure S1A,B**). To validate the function of the two predicted signals, we also generated GFP-tagged plasmids encoding each of the NLS deletion mutants (ΔNLS1 and ΔNLS2) (**Figure 2A**). In HeLa cells, RBBP5-GFP WT localized predominantly to the nucleus, with only minor cytoplasmic distribution. However, deletion of NLS1 resulted in exclusively cytoplasmic localization, whereas deletion of NLS2 did not alter the nuclear accumulation (**Figure 2B,C**). Consistent with this, nuclear-cytoplasmic fractionation assays confirmed that loss of NLS1 obviously reduced RBBP5 nuclear import (**Figure 2D**). These results indicate that NLS1 serves as the functional nuclear targeting signal for RBBP5.

**Figure 2.**
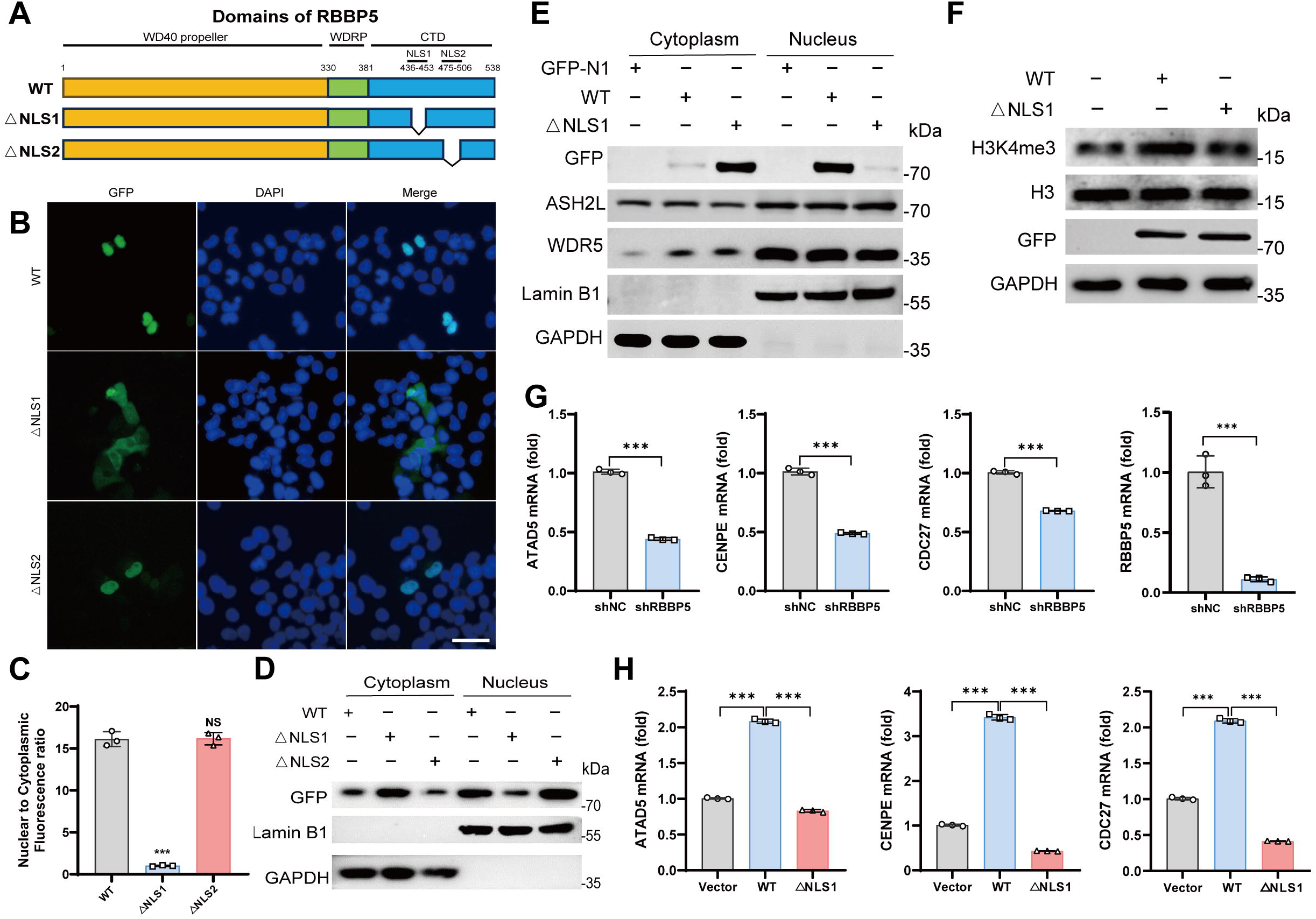
NLS1 is crucial for the nuclear localization and transcriptional activity of RBBP5. (**A**) Prediction of NLS domains in RBBP5, mapped to residues 436–453 or 475–506. Schematic diagrams show the full-length RBBP5 protein and its NLS deletion mutants. (**B**) Subcellular localization of RBBP5-GFP wild-type (WT), ΔNLS1, and ΔNLS2 in transfected HeLa cells, as detected by fluorescence microscopy. Scale bar: 50 μm. (**C**) The nuclear to cytoplasmic fluorescence ratio in panel B. (**D**) WB analysis of RBBP5 distribution following nuclear cytoplasmic fractionation and extraction of insoluble material in RBBP5-GFP WT, ΔNLS1, and ΔNLS2 transfected cells. Lamin B1 was used as the nuclear marker and GAPDH as the cytoplasmic marker. **(E)** WB analysis of the distribution of ASH2L and WDR5 following nuclear cytoplasmic fractionation and extraction of insoluble material in transfected cells with GFPN1, WT, and ΔNLS1. (**F**) WB analysis of H3K4me3, H3, and GFP in transfected cells with WT and ΔNLS1. (**G**, **H**) qRT-PCR analysis of selected target gene expression after RBBP5 knockdown or overexpression of RBBP5-GFP WT or ΔNLS1 mutant. Data represent mean ± SEM of 3 independent experiments. Significance by Student’s t-test: *P < 0.05, **P < 0.01, ***P < 0.001; NS, not significant.

To further determine whether the effect of NLS1 deletion on transcriptional activity is associated with other proteins of the MLL/SET1 complex, we performed nuclear-cytoplasmic fractionation assays. The results showed that NLS1 deletion reduced nuclear import of RBBP5, whereas the nuclear translocation of WDR5 and ASH2L remained unaffected (**Figure 2E**). However, the absence of NLS1 also reduced the methylation level of H3K4 (**Figure 2F**). This finding suggests that removing the NLS from RBBP5 does not alter the subcellular localization of other components of the MLL/SET1 complex, but it can change the methylation level of H3K4.

RBBP5 is known to act as a transcription factor regulating the expression of various genes, including ATAD5 [25]. To further examine the role of its NLS in transcriptional activity, we designed primers for several RBBP5-target genes. RBBP5 was efficiently knocked down using shRNA, which directly led to reduced expression of ATAD5, CENPE, CDC27 (**Figure 2G**) and other related genes (**Supplementary Figure S2A**), confirming RBBP5’s regulatory function. We then compared the effects of expressing RBBP5-GFP WT versus the ΔNLS1 mutant. Overexpression of RBBP5-GFP WT increased the expression of ATAD5, CENPE, CDC27 and all additional targets. In contrast, the ΔNLS1 mutant failed to upregulate any of these genes (**Figure 2H**, **Supplementary Figure S2B**). These data clearly demonstrate that NLS1 is essential for the nuclear localization and transcriptional activity of RBBP5.

### The NLS1 of RBBP5 facilitates the entry of proteins into the nucleus

To elucidate the critical role of NLS1 in the nuclear entry of RBBP5, we constructed the GFP-NLS1 plasmid and utilized GFP-SV40 as a positive control. The nuclear-cytoplasmic separation experiment demonstrated that GFP-NLS1 and GFP-SV40 are predominantly localized in the nucleus, with only a minor fraction present in the cytoplasm, but GFP is mainly distributed in the cytoplasm (**Figure 3A,B**). Consistent with this, nuclear cytoplasmic fractionation assays confirmed the conclusion (**Figure 3C**). Furthermore, BIMAX2 and Importazole were employed to inhibit the nuclear import process mediated by importin α/β1. The results indicated that both BIMAX2 and Importazole altered the localization of NLS1 (**Figure 3D-F**). Collectively, these findings suggest that the NLS1 of RBBP5 mediates protein nuclear translocation through importin α and importin β1.

**Figure 3.**
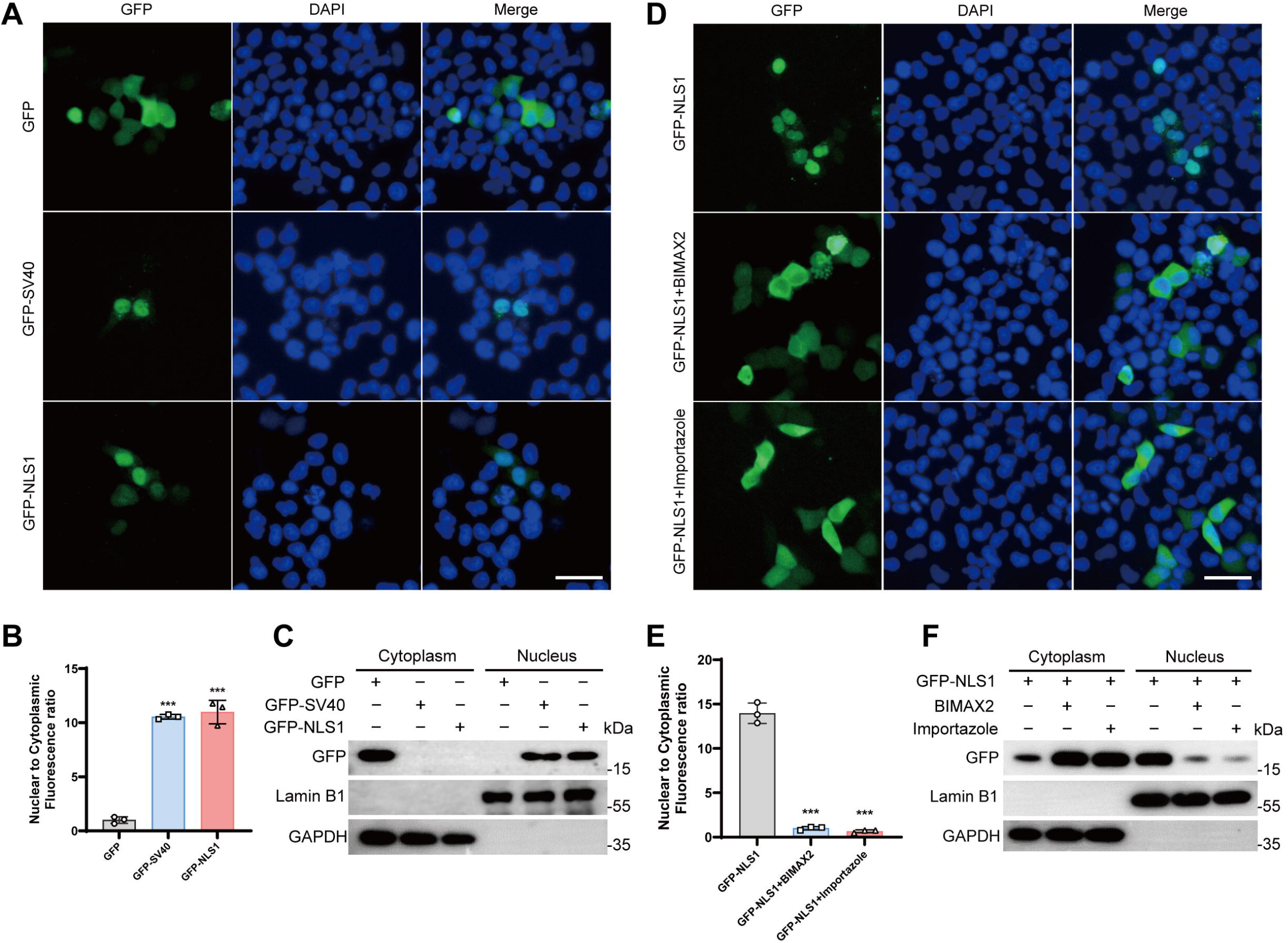
NLS1 of RBBP5 facilitate the entry of proteins into the nucleus. (**A**) Subcellular localization of GFP in transfected HeLa cells with GFP, GFP-SV40, and GFP-NLS1, as detected by fluorescence microscopy. Scale bar: 50 μm. (**B**) The nuclear to cytoplasmic fluorescence ratio in panel A. (**C**) WB analysis of GFP distribution following nuclear cytoplasmic fractionation and extraction of insoluble material in transfected cells with GFP, GFP-SV40, and GFP-NLS1. Lamin B1 was used as the nuclear marker and GAPDH as the cytoplasmic marker. (**D**) Subcellular localization of GFP in GFP-NLS1 transfected HeLa cells, with or without the treatment of BIMAX2 and Importazole, as detected by fluorescence microscopy. Scale bar: 50 μm. (**E**) The nuclear to cytoplasmic fluorescence ratio in panel D. (**F**) WB analysis of GFP distribution following nuclear cytoplasmic fractionation and extraction of insoluble material in GFP-NLS1 transfected cells, with/without the treatment of BIMAX2 and Importazole. Data represent mean ± SEM of 3 independent experiments. Significance by Student’s t-test: *P < 0.05, **P < 0.01, ***P < 0.001; NS, not significant.

### Restoration of NLS1 to the NLS1-deleted mutant of RBBP5 rescues its nuclear import and transcriptional activity

To further characterize the nuclear import function of the NLS1, we performed rescue experiments by reintroducing NLS1 at the C-terminus of the NLS1-deficient RBBP5 mutant (recomΔNLS1). Both nuclear-cytoplasmic fractionation and immunofluorescence assays confirmed that this rescue promoted nuclear entry of RBBP5 (**Figure 4A-C**), and NLS1 replenishment simultaneously increased the methylation level of H3K4 (**Figure 4D**). At the same time, the restored nuclear localization in turn rescued the transcriptional activity of downstream targets (**Figure 4E**). Together, these results demonstrate that the transcriptional function of RBBP5 is intimately tied to its nuclear localization.

**Figure 4.**
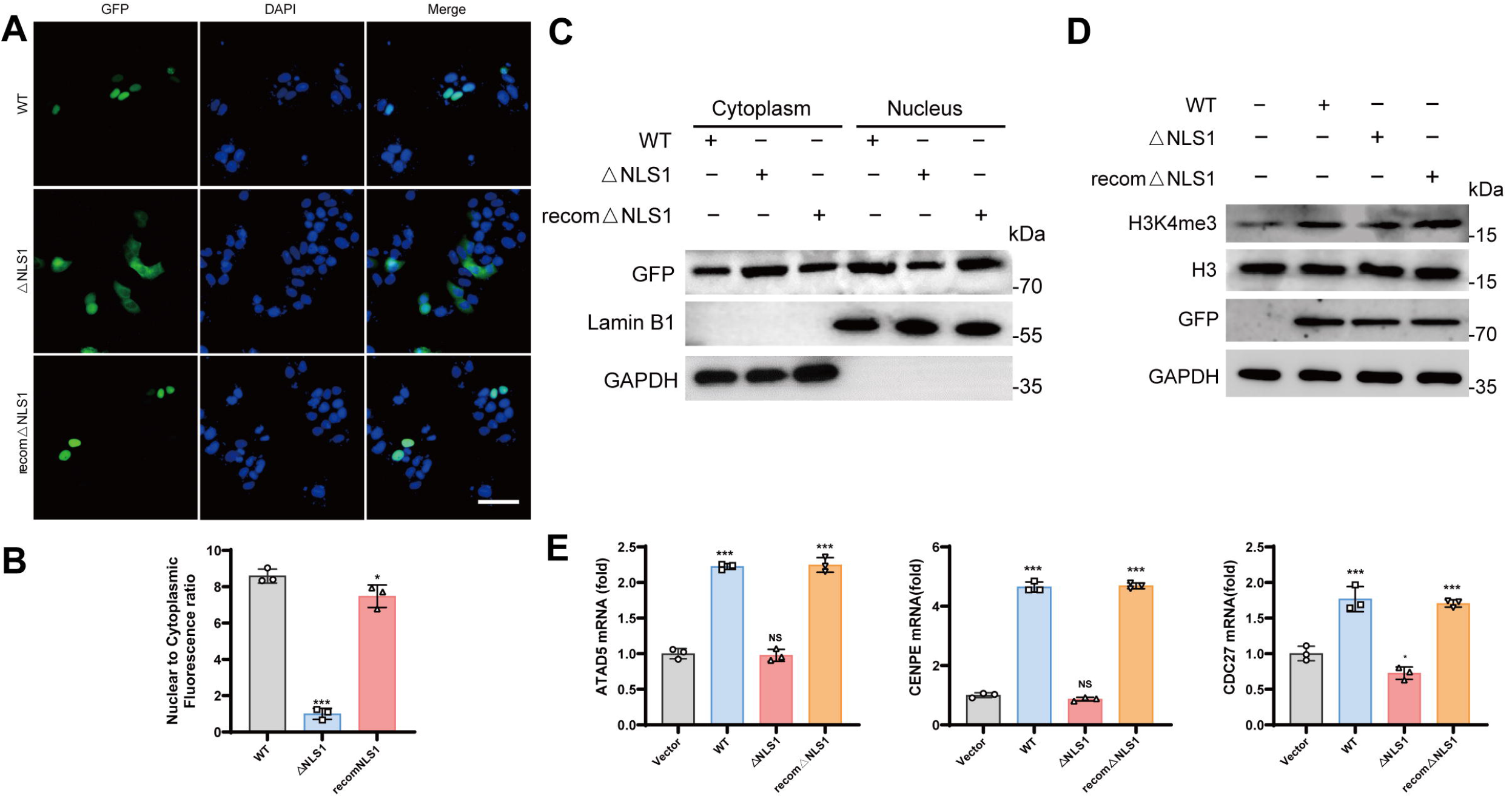
Restoration after deletion of NLS1 promotes nuclear import and rescues transcriptional activity of RBBP5. (**A**) Subcellular localization of GFP in transfected HeLa cells with WT, ΔNLS1, and recomΔNLS1, as detected by fluorescence microscopy. Scale bar: 50 μm. (**B**) The nuclear to cytoplasmic fluorescence ratio in panel A. (**C**) WB analysis of the distribution of GFP following nuclear cytoplasmic fractionation and extraction of insoluble material in transfected cells with WT, ΔNLS1, and recomΔNLS1. (**D**) WB analysis of H3K4me3, H3, and GFP in transfected cells with WT, ΔNLS1, and recomΔNLS1. (**E**) qRT-PCR measurement of target gene expression in transfected cells with WT, ΔNLS1, and recomΔNLS1. Data represent mean ± SEM of 3 independent experiments. Significance by Student’s t-test: *P < 0.05, **P < 0.01, ***P < 0.001; NS, not significant.

### RBBP5 possesses a bipartite NLS that depends on multiple key amino acid residues for nuclear localization

We further predicted the NLS sequence via the online NucPred tool (**Supplementary Figure S1B**) and found that it contains two discrete basic amino acid clusters at both terminals accordingly implying a typical bipartite NLS characteristic. Consequently, we mutated the adjacent basic amino acid clusters to investigate NLS1’s involvement in RBBP5 nuclear localization. Various protein mutants were designed to modify charge, polarity, and side chain size, aiming to assess their impact on nuclear localization. Among the mutants tested, both K437A/R438A and K449A/K450A/K451A, as well as the combined mutation K437A/R438A/K449A/K450A/K451A, significantly restricted the nuclear localization of RBBP5 (**Figure 5A-C**). Additionally, these mutants altered the expression of ATAD5, CENPE, CDC27 (**Figure 5D**). Collectively, these findings confirm that NLS1 possesses canonical bipartite NLS properties.

**Figure 5.**
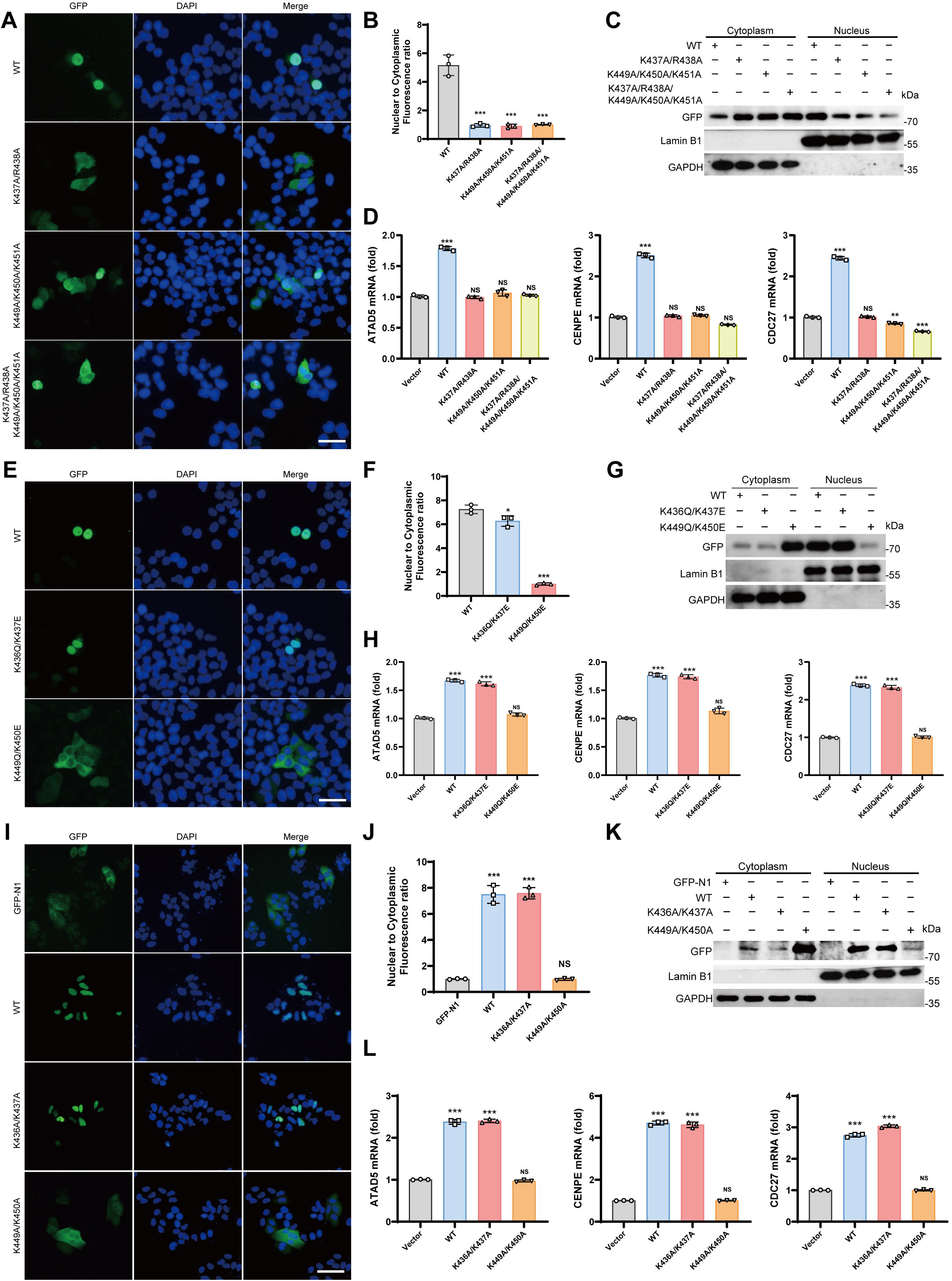
RBBP5 possesses a bipartite NLS that depends on multiple key amino acid residues for nuclear localization. (**A**) Subcellular localization of RBBP5-GFP, mutants of K437A/K438A, K449A/K450A/R451A, and K437A/K438A/K449A/K450A/R451A in transfected HeLa cells, as detected by fluorescence microscopy. Scale bar: 50 μm. (**B**) The nuclear to cytoplasmic fluorescence ratio in panel A. (**C**) WB analysis of RBBP5 distribution following nuclear cytoplasmic fractionation and extraction of insoluble material in RBBP5-GFP WT, mutants of K437A/K438A, K449A/K450A/R451A, and K437A/K438A/K449A/K450A/R451A transfected cells. Lamin B1 was used as the nuclear marker and GAPDH as the cytoplasmic marker. (**D**) qRT-PCR analysis of selected target gene expression in RBBP5-GFP WT and mutants transfected cells. (**E, I**) Subcellular localization of RBBP5-GFP WT and the indicated point mutants–K436Q/K437E and K449Q/K450E (E), or K436A/K437A, K449A/K450A (I)–in transfected HeLa cells, as visualized by fluorescence microscopy. Scale bar: 50 μm. (**F, J**) The nuclear to cytoplasmic fluorescence ratio in panel E and I. (**G, K**) WB analysis of RBBP5 distribution following nuclear cytoplasmic fractionation and extraction of insoluble material in mutants transfected cells. (**H, L**) qRT-PCR measurement of target gene expression in RBBP5-GFP WT or the specified point mutants transfected cells. Data represent mean ± SEM of 3 independent experiments. Significance by Student’s t-test: *P < 0.05, **P < 0.01, ***P < 0.001; NS, not significant.

We next used the PSORT II prediction server to identify potential key amino acid residues within NLS1 and introduced corresponding mutations (**Supplementary Figure S1C**). Two sets of double mutants were generated to assess the functional significance of the predicted sites. To visualize how the two basic clusters engage importin α, we modeled the RBBP5 NLS peptide with KPNA1-7 using AlphaFold (**Supplementary Figure S4**). In the WT models the upstream cluster (K436/K437/R438) lies adjacent to the minor NLS-binding pocket, whereas K449-K453 occupies the major pocket. These model-based observations support a bipartite arrangement with paralog-dependent tolerance at the minor site. In one set, lysine (K) was replaced with glutamine (Q) or glutamate (E) to alter the surface charge environment, while in the other, lysine (K) was substituted with alanine (A) to trim the native side chain and eliminate charged groups. The double mutation K449Q/K450E caused RBBP5 to be retained in the cytoplasm, whereas mutations at K436Q/K437E had little impact on nuclear localization (**Figure 5E-G**). Consistently, the K449Q/K450E mutant also failed to induce the expression of ATAD5, CENPE, CDC27 (**Figure 5H**), and other RBBP5 target genes (**Supplementary Figure S2C**). Moreover, the K449A/K450A mutant, but not the K436A/K437A mutant, reduced RBBP5 nuclear accumulation (**Figure 5I-K**). Accordingly, the K449A/K450A mutant also suppressed the expression of ATAD5, CENPE, and CDC27 (**Figure 5L**). Collectively, these findings identify residues 449 and 450 as critical determinants of NLS1 function of RBBP5.

Since the K436A/K437A mutant exhibited negligible or no effect on nuclear localization, whereas the K437A/R438A mutant markedly impaired nuclear import function, we generated individual K437A and R438A mutants to verify the importance of the R438 residue. Mutation of either residue alone did not alter RBBP5 localization (**Supplementary Figure S3A-C**) or the expression of downstream transcription factors (**Supplementary Figure S3D**), suggesting that K437 and R438 function cooperatively to support importin α-dependent nuclear targeting and that the bipartite NLS is disrupted by simultaneous mutation of both residues, but not by either residue alone.

## Discussion

RBBP5 is a conserved scaffold protein that coordinates the assembly of the KMT2 family methyltransferase complex. Together with WDR5, ASH2L, and DPY30, RBBP5 forms the WRAD complex, which functions as an H3K4 methyltransferase and regulates H3K4 methylation. This complex plays critical roles in transcription, cell proliferation, and tumor regulation [12, 26, 27]. Notably, all enzymatic activities and functions of RBBP5 are confined to the nucleus and cannot occur in the cytoplasm. Importantly, nuclear localization is a prerequisite for WRAD assembly and the initiation of HKMT activity [28].

Previous studies have not identified a classical NLS in RBBP5; however, some investigations suggest that basic amino acid-enriched regions at the C-terminal, such as the CTD3 motif, may facilitate nuclear localization [28]. Subsequent research revealed that a linear peptide segment of approximately 50 amino acids located in the middle of RBBP5 binds to WDR5 at one end and ASH2L at the other, thereby forming the MLL1 histone methyltransferase complex. This finding indicates that the nuclear import of RBBP5 depends on its complex formation with WDR5 and other proteins [29]. Using predictive tools, we identified potential NLSs within RBBP5 and pinpointed amino acids 436-453 as crucial for its nuclear translocation via interaction with importin α. Furthermore, the absence of an NLS not only affects its localization but also results in the loss of its transcriptional regulatory function. The findings of this study indicate that mutations leading to nuclear import defects can influence downstream transcriptional responses, but gene expression abnormalities are unlikely solely attributed to aberrant nuclear import. Dysfunctions in assembling functional protein complexes, changes in protein turnover and stability, and reduced protein-chromatin binding capacity can each or collectively instigate irregular transcriptional control. Present experimental findings do not allow for a quantitative differentiation of the contributions of these mechanisms. Consequently, techniques like assessing complex integrity, monitoring protein stability through tracking experiments, and conducting chromatin binding correlation analyses are essential to elucidate the coordinated regulation of downstream transcription factor expression by multiple molecular pathways.

In a bipartite NLS, the upstream and downstream clusters of amino acids are interdependent and essential, collectively determining protein localization in cells [30]. Our further research, based on the predicted NLS1 sequence that contains two clusters of basic amino acids—a hallmark of bipartite NLS—revealed that both the NLS1-deficient mutant and systematic mutations of the upstream and downstream basic amino acids, as well as point mutations of specific key residues, significantly affect the nuclear localization signal of RBBP5. Such disruptions can impair the expression of downstream target molecules such as ATAD5, CENPE, and CDC27, thereby affecting the transcriptional functions associated with RBBP5. Prior research has demonstrated that RBBP5 deficiency reduces H3K4 methyltransferase activity, leading to decreased H3K4 methylation levels and implicating it in various tumors [31–33].This study underscores the impact of NLS on both nuclear localization and transcriptional functions, suggesting potential novel diagnostic and therapeutic avenues for clinical applications.

In human cells, the seven Importin α paralogs are categorized into three subfamilies: α1, α2, and α3. Each paralog possesses a conserved IBB domain, an RM repeat NLS-binding region, and a C-terminal functional segment, which collectively recognize basic NLSs and facilitate their assembly into the nuclear transport complex [34, 35]. While mediating the classical nuclear import process, different paralogs exhibit variations in substrate recognition. For instance, KPNA2 acts as a versatile transport receptor; KPNA3/4 show a preference for binding spatially constrained or modified NLSs; and the remaining paralogs exhibit greater affinity for non-classical NLSs [36, 37]. The NLS1 of RBBP5 exhibits diverse interactions with various paralogs of the KPNA family, albeit with varying binding affinities. This variability may stem from the distinct affinities of the two basic motifs within the bitypic NLS for different KPNA paralogs, facilitating a broad-spectrum binding capacity. In instances where the expression of a specific KPNA is altered in pathological states, alternative KPNA subtypes can potentially compensate, facilitating the nuclear translocation of RBBP5 to uphold its functional integrity. The importin α/β1 dependent nuclear import model is supported by our current observations but still requires further biochemical validation.

Our mutational analysis revealed that the K436A/K437A substitution barely altered nuclear localization, whereas the K437A/R438A double mutation markedly impaired nuclear import. However, the single K437A or R438A mutation did not affect RBBP5 subcellular localization. These data indicate that these basic residues act synergistically to support importin α-dependent nuclear targeting and that ablation of any single residue is insufficient to disrupt this motif. Importin α has been shown to recognize a spectrum of NLS architectures, including atypical hybrid bipartite signals with unequal contributions from the two basic clusters [21]. These findings indicate that the RBBP5 motif may represent an atypical bipartite NLS that requires the synergistic participation of multiple basic residues to achieve efficient nuclear import.

Binding register shift: R438 is predicted by our AlphaFold models to lie close to the P2’ position of the minor binding pocket. Because the minor pocket preferentially accommodates arginine, substitution of R438 with alanine may allow a neighboring lysine (e.g. K436 or K437) to shift into this pocket by a register change, thereby preserving nuclear localization in single mutants [38]. Accessibility/structural masking: Residues 436-438 may influence the conformational exposure of the downstream monopartite-like cluster (K449/K450/K451). Simultaneous substitution of K437 and R438 could reduce the accessibility of this downstream cluster to the major binding site of importin α [21].

Prior research has suggested that the MLL/SET1 complex assembles in the nucleus, but the precise mechanisms governing the nuclear import of its individual subunits remain unclear [39]. Our findings show that deleting the NLS1 sequence in RBBP5 hinders the nuclear import of RBBP5 specifically, while leaving the nuclear localization of WDR5 and ASH2L unaffected. These results indicate that individual subunits of the MLL/SET1 complex are capable of nuclear import independently. In overexpression systems, RBBP5 enters the nucleus on its own, suggesting that RBBP5 harbors an intrinsic capacity for autonomous nuclear import. Notably, this finding does not suffice to demonstrate that endogenous RBBP5 is predominantly translocated into the nucleus as a free monomer under physiological conditions. Overexpression tends to generate a non-physiological pool of free RBBP5; under physiological conditions, endogenous RBBP5 may still associate with other complex components such as WDR5 and ASH2L prior to or during nuclear import. Notably, restoring NLS1 rescues both the nuclear positioning and transcriptional function of RBBP5, confirming the indispensable nature of NLS1-mediated nuclear import for RBBP5 to activate downstream genes. Even when WDR5 and ASH2L are functional, retaining RBBP5 in the cytoplasm disrupts normal transcriptional control, emphasizing the crucial significance of RBBP5’s nuclear localization in epigenetic regulation. However, the possibility of RBBP5 entering the nucleus through non-classical pathways, such as importin β and RanGTP, remains uncertain and may require further in vitro experiments for validation. The steady-state accumulation of protein in the nucleus is likely regulated by the balance between nuclear import and export dynamics. Our findings support an importin α-dependent nuclear import mechanism for RBBP5. Nevertheless, the potential involvement of CRM1-dependent nuclear export signals (NES) cannot be dismissed. Similarly, the AlphaFold-based binding modes represent computational predictions (**Supplementary Figure S4**) and will require validation by in vitro binding assays or structural determination. Additional bioinformatics analyses and experimental validation are warranted.

## Acknowledgements

This work was supported by the National Natural Science Foundation of China (82371779), Anhui Provincial Natural Science Foundation (2308085MC77), Research Fund of Anhui Institute of Translational Medicine (2023zhyx-B16), the Natural Science Research Projects of Anhui Provincial Universities (2023AH050641, 2024AH050674). We also thank DeepSeek for its assistance in polishing the language of this paper.

## Author contributions

Kezhen Wang and Linchao Li designed the experiments. Linchao Li, Miao He, Siyi Ding, Xiaoye Yang, Xinran Li, Siyu Jin, Junjie Li, Xiaowei Tie, Luoxue Hua, Zifang Zhuang, and Jiaang Chen performed the experiments. Kezhen Wang, Miao He, and Tao Guo conceived and supervised this study. Kezhen Wang and Linchao Li analyzed the data. Linchao Li, Miao He and Kezhen Wang wrote the manuscript. All authors read and approved the final manuscript.

