## Supplemental file for "Functional Identification and Characterization of the Nuclear Localization Signal in RBBP5"

**Supplemental information**

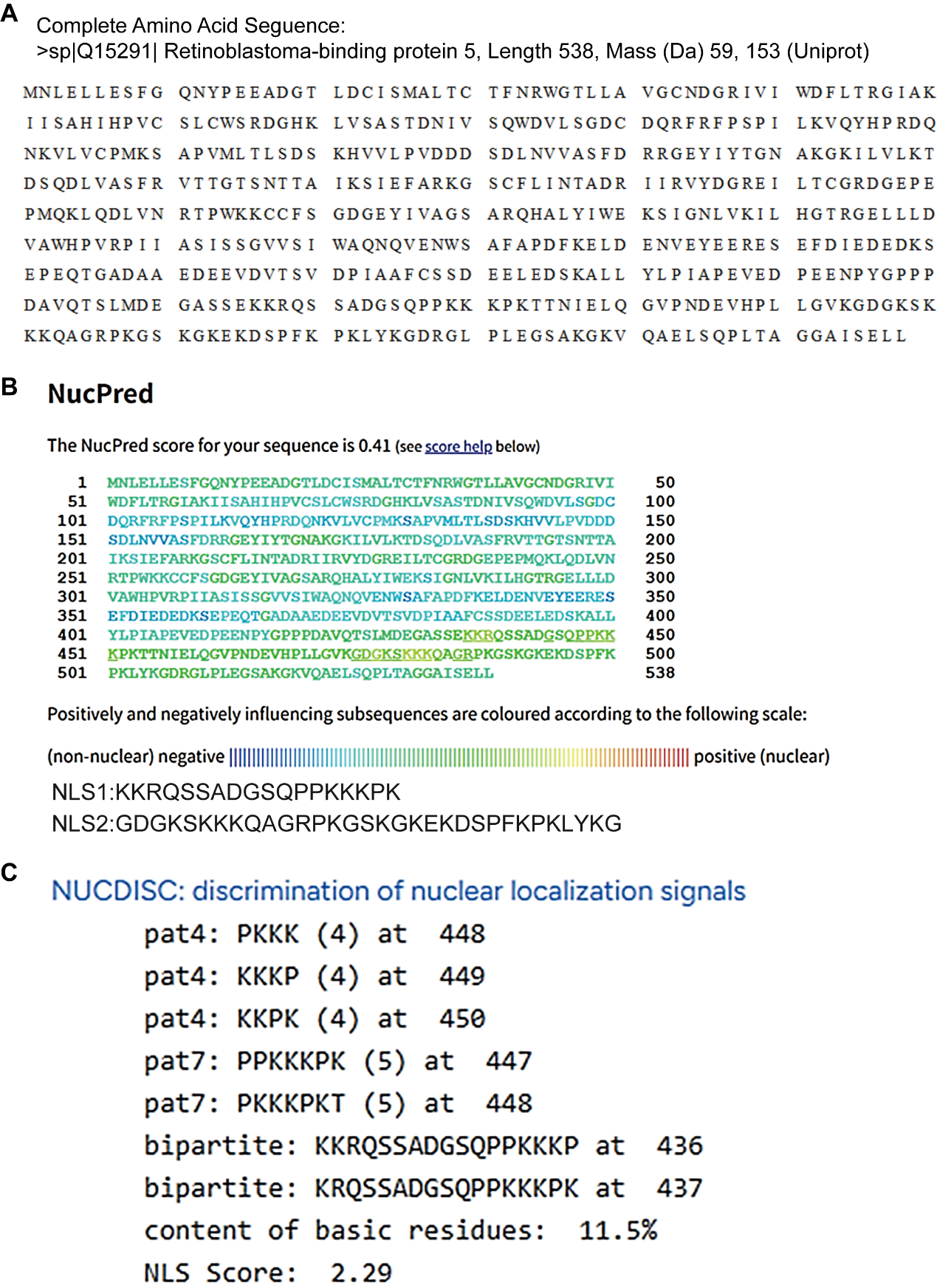

**Figure S1. Protein sequence and predicted NLSs of RBBP5.**

(**A**) Full-length amino acid sequence of human RBBP5. (**B**) NLS prediction for RBBP5 using the NucPred online tool (https://nucpred.bioinfo.se/cgi-bin/single.cgi). (**C**) Key residue analysis of the predicted NLS performed with the PSORT II prediction server (https://www.genscript.com/psort.html).

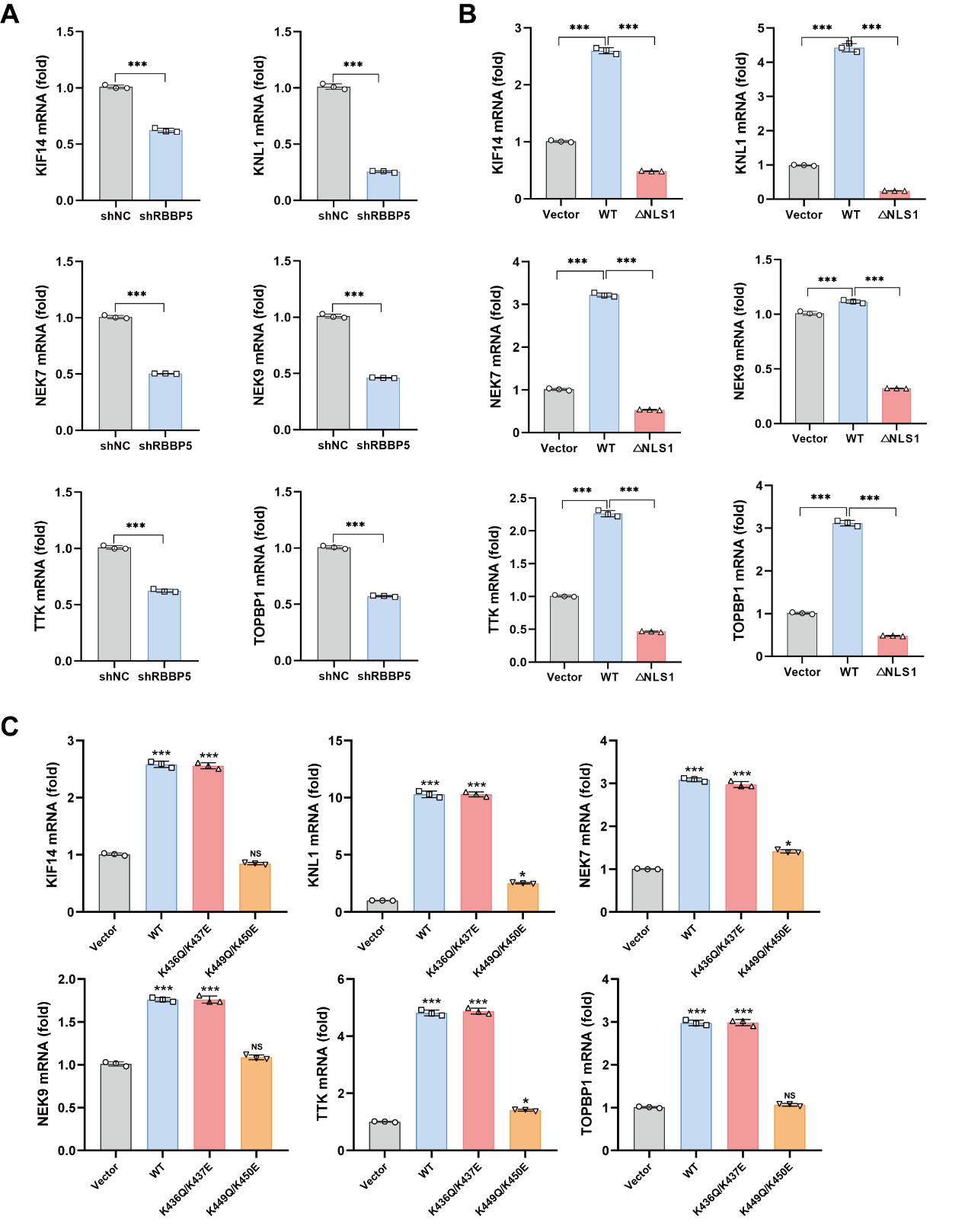

**Figure S2. Expression analysis of RBBP5-regulated target genes.**

(**A**) qRT-PCR analysis of selected genes following RBBP5 knockdown. (**B**) qRT-PCR analysis of target genes after transfection with RBBP5-GFP WT or ΔNLS1. (**C**) qRT-PCR analysis of target genes in cells expressing RBBP5-GFP WT or the indicated lysine-to-glutamine point mutants (K436Q/K437E, K449Q/K450E,).

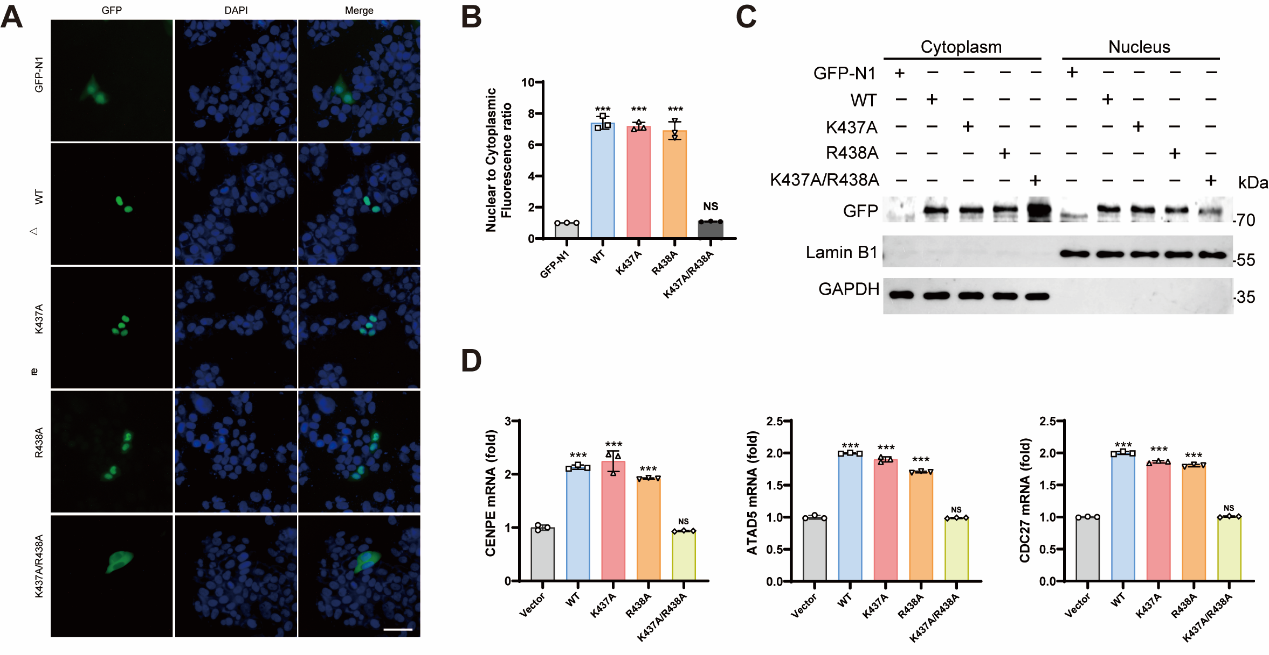

**Figure S3. Mutation of K437 and R438 alters the nuclear localization of the protein and the transcription of its downstream target genes.**

(A) Representative fluorescence images showing subcellular distribution of GFP-tagged wild-type (WT), K437A, R438A, and K437A/R438A mutant proteins. Nuclei were stained with DAPI. Merged images are shown. Scale bar is indicated. (**B**) Quantitative analysis of nuclear-to-cytoplasmic fluorescence (Fn/c) ratio. (**C**) Western blot analysis of wild-type and mutant proteins in cytoplasmic and nuclear fractions. Lamin B1 and GAPDH were used as nuclear and cytoplasmic loading controls, respectively. (**D**) qPCR analysis of the relative mRNA levels of cell-cycle-related target genes CENPE, ATAD5, and CDC27. ***P < 0.001; NS, not significant.

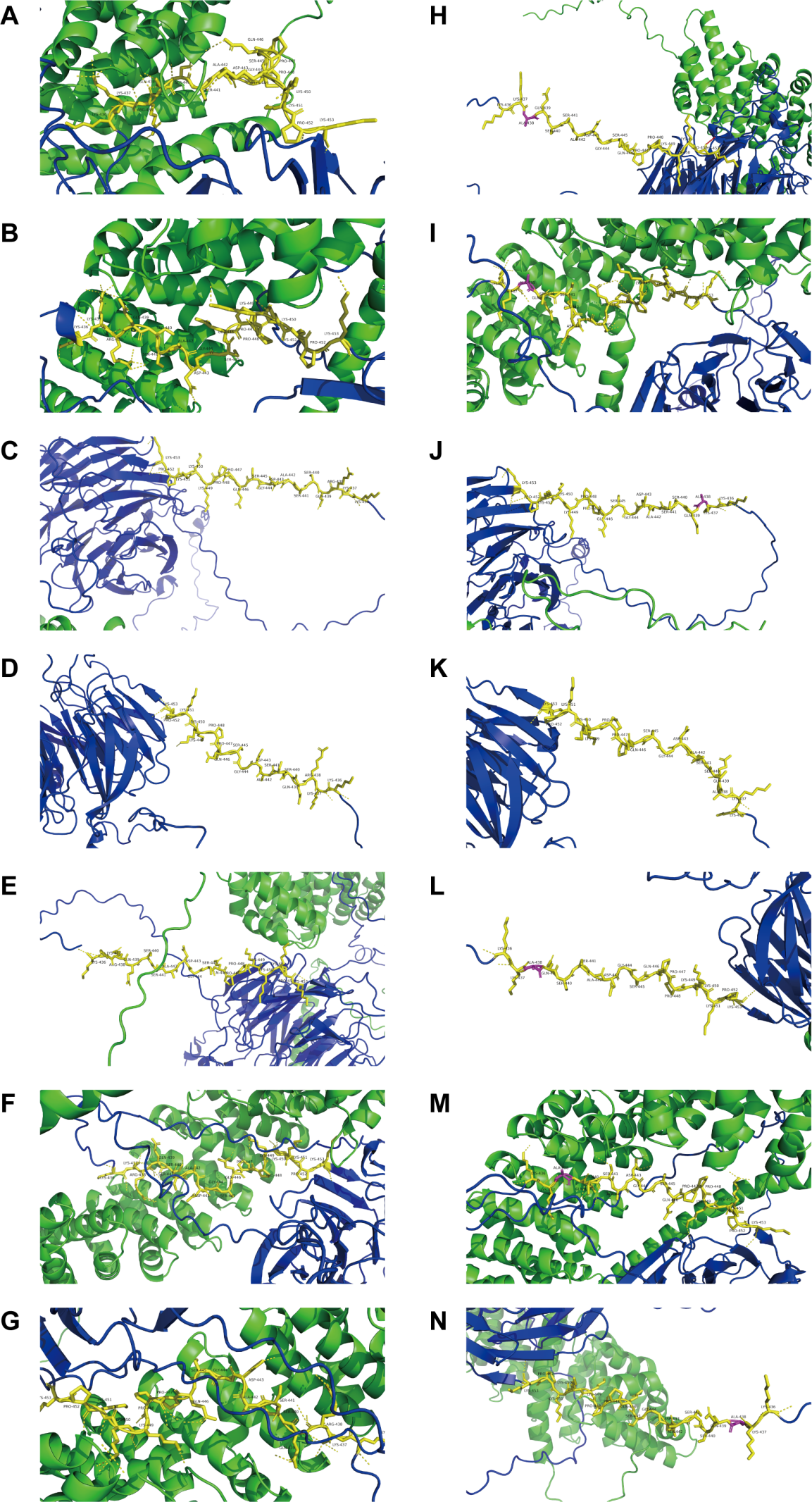

**Figure S4. AlphaFold 3-predicted complexes of RBBP5 (wild-type and R438A) with KPNA1-KPNA7.**

(A-G) Predicted complexes of wild-type RBBP5 with KPNA1 (A), KPNA2 (B), KPNA3 (C), KPNA4 (D), KPNA5 (E), KPNA6 (F) and KPNA7 (G), respectively. (H-N) Corresponding complexes with the RBBP5 R438A mutant. KPNA is shown as a blue cartoon and RBBP5 as a green cartoon; the putative nuclear localization signal-like region of RBBP5 (residues 436-453) is rendered as yellow sticks with residue labels, Arg438 is highlighted in magenta, and yellow dashed lines indicate predicted hydrogen bonds. All structures are the top-ranked models predicted by AlphaFold using full-length sequences without experimental restraints.

**Table S1. Sequences of primers used in this study**

| Purpose | Sequence (5’-3’) |
| --- | --- |
| Primers for qRT-PCR of human ATAD5 | AAAAGCGGTAACTCTGCTGC |
|  | TCAGCCTCCAGTTCTTGTTTAC |
| Primers for qRT-PCR of human CENPE | AGGGAGAAAAGAGCAGGCAT |
|  | GGTTCACCCTTCTCTCTGCT |
| Primers for qRT-PCR of human CDC27 | TGGCAACCTGTTATTACCGC |
|  | TTTGTTCCCCTTCTGCAAGC |
| Primers for qRT-PCR of human KIF14 | GTGGAACACCCTGACACGAA |
|  | GTGGTGCTGCTAGCTTCTCA |
| Primers for qRT-PCR of human KNL1 | CTCAGCCTCCCAGAAACAGA |
|  | GCATGTTTCCTTTCACGGGT |
| Primers for qRT-PCR of human NEK7 | AGGCCTTACGACCGGATATG |
|  | TCCATCCAAGAGACAGGCTG |
| Primers for qRT-PCR of human NEK9 | GTGGTCACAGTGGAGAAGGA |
|  | CACCTGACGGATAGCTTTGC |
| Primers for qRT-PCR of human TTK | ATTTTCCGGTTCACTTGGGC |
|  | TGGTGGCATGTTCTCTCCAT |
| Primers for qRT-PCR of human TOPBP1 | GGGCAGAGGACTTCCCTTTC |
|  | AGACTGCCTCAGTGCCTCTA |
| Primers for qRT-PCR of human RBBP5 | CCAAGAAGAAGCAAGCAGGC |
|  | ATTGCTCCTCCTGCTGTCAA |
| Target sequence for constructing plasmid shRBBP5 | GCCTTCTGTAGCAGTGATGAA |
